# First Isolation and Characterisation of Bacteriophages Infecting *Finegoldia magna*

**DOI:** 10.64898/2026.12.11.773223

**Authors:** Nan Hao, Robert Fitridge, Sarah Vreugde, Keith E. Shearwin

## Abstract

*Finegoldia magna* is a Gram-positive obligate anaerobe frequently found in chronic wounds, but its bacteriophages remain unexplored. *F. magna* was cultured from 11/14 diabetes-related foot ulcer swabs. Long-read sequencing produced complete circular genomes for all 11 isolates and revealed at least one prophage-associated region in every genome. Although direct and enrichment-based isolation phage approaches detected no plaque-forming phages, mitomycin C induction enabled isolation of three temperate phages, which were named Ranni, Malenia and Miquella. The phages differed in morphology, genome sequence and inferred DNA-packaging strategy, and none had a close complete-genome match in current databases. Ranni showed the broadest activity, inhibiting growth of 8 of 12 *F. magna* strains, whereas Malenia and Miquella had limited effects. Despite its limited lytic activity, Miquella established lysogeny in a non-isolation host. Eight predicted endolysins from prophages of *F. magna* and related Gram-positive anaerobic cocci were screened using filtered lysates prepared from engineered *Escherichia coli* expression strains. LysRanni, the predicted endolysin encoded by Ranni, was prioritised because the corresponding lysate inhibited most *F. magna* strains. Notably, the strain from which Ranni was induced, was not inhibited by Ranni phage but showed sustained growth inhibition following exposure to LysRanni-containing lysate. These findings uncover diverse phage–host interactions in *F. magna* and identify LysRanni as a candidate endolysin for purification and biochemical characterisation.

**IMPORTANCE:** *Finegoldia magna* is common in chronic wounds and other difficult-to-treat infections, but no phages infecting this anaerobic bacterium had previously been experimentally characterised. We recovered three phages by inducing dormant phages carried within clinical *F. magna* genomes. The phages differed in structure, genome organisation and activity against clinical isolates. Miquella also infected a second strain and integrated into its genome, demonstrating that these phages can establish lysogeny in new hosts. Filtered lysate prepared from cells expressing LysRanni, the cell-wall-degrading enzyme encoded by Ranni, inhibited multiple *F. magna* strains, including DFU04_10, which was not inhibited by intact Ranni phage. By linking prophage diversity with experimentally observed infection, lysogen formation and endolysin activity, this study expands our understanding of phage–host interactions in obligate anaerobes and provides a foundation for developing phage-derived antimicrobials against *F. magna*.

## INTRODUCTION

Diabetes-related foot ulcers (DFUs) are a critical and frequently encountered complication among diabetic patients, affecting 15-25% of individuals at some point in their lifetime (1). The etiology of DFUs is multifactorial, involving both intrinsic and extrinsic factors. Intrinsic factors include peripheral neuropathy, impaired blood flow to the extremities, and structural abnormalities in the foot, while extrinsic factors typically involve trauma and mechanical pressures that lead to plantar tissue damage (2). The chronic nature of these ulcers, combined with an impaired immune response associated with diabetes, creates a favourable environment for infection and makes DFUs a leading cause of hospitalization among patients with diabetes. (3). Moreover, DFUs are often colonized by diverse microbial communities that form biofilms (4). The biofilms shield the bacteria from both antimicrobial agents and immune clearance, complicating treatment and often resulting in severe complications such as osteomyelitis and lower limb amputation (5).

Understanding the microbial landscape of DFUs is therefore essential for effective treatment. Among the organisms increasingly detected in these wounds, obligate anaerobes such as *Finegoldia magna* (*F. magna*) have emerged as clinically significant (6–11). Although DFUs are generally exposed to oxygen, anaerobes persist by co-aggregating with facultative anaerobes and aerobes within polymicrobial biofilms (12). *F. magna* and other anaerobes are particularly prevalent in deeper, chronic ulcers linked to ischemia and necrosis (13). The microbial burden and presence of specific pathogens directly influence the healing of foot ulcers (14), underscoring the need for improved diagnostic and therapeutic strategies in diabetes related wound care.

*F. magna*, formerly *Peptostreptococcus magnus*, is a Gram-positive anaerobic coccus (GPAC) that is part of the normal human skin and mucosa microbiota but can also act as an opportunistic pathogen (15). It is frequently implicated in infections associated with prosthetic joints and orthopaedic implants (16, 17). Additionally, *F. magna* has been identified as a causative agent in necrotizing fasciitis, either alone (18, 19) or in polymicrobial infections (20, 21). Notably, all four reported cases occurred in patients with diabetes.

The pathogenesis of *F. magna* is driven by multiple factors that promote adhesion, colonization, and immune evasion (15, 22). Central to these are surface proteins such as Protein L and the *F. magna* adhesion factor (FAF). Protein L binds to immunoglobulin light chains and disrupts neutrophil functions by inhibiting their antimicrobial activity (23, 24). FAF promotes bacterial adherence to the epidermal layers and, upon deeper penetration, interacts with collagen V and fibrillin in the dermis, further facilitating the establishment of infections in deeper tissues (25, 26). In addition, the subtilisin-like extracellular serine protease SufA degrades host defence peptides and chemokines (27), enabling immune evasion and disrupting wound-healing processes, particularly fibrin network formation.

Antibiotic resistance in *F. magna* is an increasing concern, with approximately one-quarter to two-thirds of isolates displaying resistance to cefepime, levofloxacin, doxycycline, and clindamycin (28). Its ability to form biofilms with other bacteria in chronic wounds (8) further complicates treatment. Collectively, these challenges highlight the urgent need for alternative approaches to manage *F. magna* infections in DFUs.

Bacteriophages (phages) represent a promising but underexplored therapeutic option for anaerobic pathogens. While phage therapy has regained attention as a means to address antimicrobial resistance (29), the vast majority of characterized phages target aerobes or facultative anaerobes. Only a small number of phages infecting obligate anaerobes have been reported, and these are almost exclusively associated with gut-resident genera (30, 31). To date no phage has been described for *F. magna*. Given the clinical importance of *F. magna*, identifying and characterizing phages capable of targeting this species is of considerable therapeutic and biological interest.

In this study, we report the first isolation and characterisation of bacteriophages infecting *F. magna*. Using clinical isolates obtained from South Australian DFU patients, we performed genomic analyses, identified inducible prophages, examined their morphology and host range, and demonstrated the formation of a novel *F. magna* lysogen. These findings expand the currently limited knowledge of phages infecting obligate anaerobes and provide a foundation for future development of phage-based strategies to manage *F. magna* infections.

## RESULTS

### Isolation of *Finegoldia magna* from diabetes-related foot ulcers

Swab samples were collected from 19 patients attending the Diabetic Foot Clinic at The Queen Elizabeth Hospital in Adelaide between February and March 2023. Written informed consent was obtained prior to sample collection. Bacteria were isolated from 14 of the 19 samples and identified using MALDI-TOF mass spectrometry.

Among the 14 patients from whom bacteria were successfully cultured, 10 (70%) carried both facultative and obligate anaerobes, three (22%) carried only facultative anaerobes, and one (7%) carried only obligate anaerobes, resulting in a total of 56 distinct isolates (Table S1). *F. magna* was the most frequently recovered obligate anaerobe, detected in 11 of the 14 patients (79%), consistent with previous reports identifying it as a common anaerobe in chronic DFUs (8, 10). It was generally found together with other obligate anaerobes, although in two patients it was the sole obligate anaerobe recovered. Additional obligate anaerobes isolated included *Peptoniphilus spp.* and *Anaerococcus spp*., including one isolate that was evolutionarily distinct from previously described *Anaerococcus* species (32).

A wide array of facultative anaerobes was also recovered, including *Streptococcus spp.*, *Staphylococcus spp.*, *Corynebacterium spp.*, *Enterobacter spp.*, *Klebsiella spp.*, *Dermabacter hominis*, *Proteus mirabilis*, and *Enterococcus faecalis* (Table S1). This diversity of co-occurring facultative and obligate anaerobes underscores the polymicrobial nature of chronic DFUs (8, 12). Taken together, these results confirm the high prevalence of *F. magna* in DFUs and provide a clinically relevant panel of isolates for subsequent genomic and phage analyses.

### Comparative genomics reveal two *F. magna* clades among DFU isolates

*De novo* genome assemblies were obtained for all 11 clinical *F. magna* isolates using Nanopore long-read sequencing. Genome sizes ranged from 1.79 to 1.97 Mb, with GC content consistently around 32% (31.8–32.4%) (Table S2). Each genome encoded approximately 1,695–1,896 predicted coding sequences, along with 48–49 tRNAs and 12 rRNAs. CRISPR array counts varied between isolates (0–2 arrays), indicative of modest genomic diversity within the cohort.

Pairwise average nucleotide identity (ANI) comparisons showed that all isolates shared ≥90% similarity (Figure 1A). Most DFU isolates shared approximately 91% ANI with ATCC 29328, whereas DFU09_01 and DFU10_01 showed substantially higher ANI values of approximately 97%. These findings indicate two genomic groups: one closely related to ATCC 29328 and a second, more divergent lineage.

**Figure 1.**
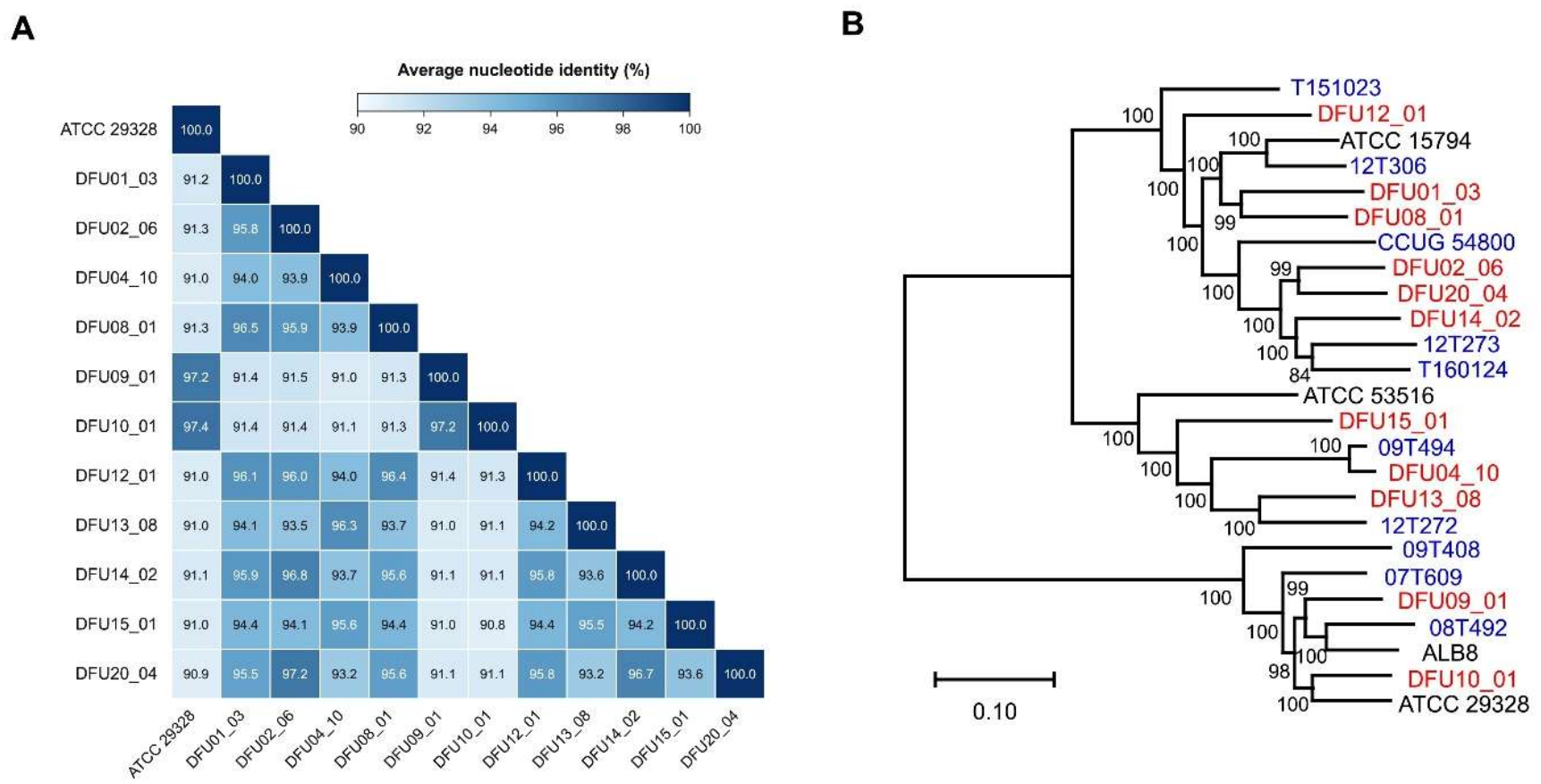
Genomic diversity of *F. magna* isolated from diabetes-related foot ulcers. (A) Pairwise average nucleotide identity (ANI) matrix comparing 11 clinical *F. magna* genomes with ATCC 29328. Values show pairwise ANI percentages. (B) Maximum-parsimony phylogenetic tree constructed from 25 *Finegoldia* genomes, including the 11 clinical isolates reported in this study (red), 10 *F. magna* isolates from orthopaedic joint implant-associated infections in Sweden (33) (blue), and reference strains ATCC 29328, ATCC 15794, ATCC 53516, and ALB8 (black). The tree topology supports the presence of two major clades previously described within the *Finegoldia* genus (33). Bootstrap values (100 replicates) are shown at the nodes, with higher values indicating stronger support for the corresponding branching relationships.

This separation was further supported by phylogenetic reconstruction (Figure 1B) incorporating 25 *Finegoldia* genomes, including all 11 DFU isolates and several previously characterised strains from scrotal abscess and orthopaedic joint implant-associated infections (Methods). The resulting maximum-parsimony tree resolved two major clades consistent with an earlier study (33). DFU09_01 and DFU10_01 clustered with ATCC 29328, consistent with the ANI comparisons. The remaining DFU isolates formed a second, more divergent *F. magna* lineage that clustered with several additional strains, indicating broader genomic diversity within the species.

### Prophage prediction and mitomycin C–mediated induction of *F. magna* phages

A second swab sample was collected from each of the 19 patients for phage isolation (see Methods). Direct plaque assays using all 11 clinical isolates and ATCC 29328 failed to detect plaque-forming phages under the conditions tested. Enrichment isolations, involving co-incubation of swab material with exponentially growing *F. magna* cultures prior to plaque assay, similarly yielded no plaques. We therefore investigated whether the *F. magna* isolates carried prophages that could be experimentally induced.

The genome sequences were initially screened for prophages using PHASTER (34). Each strain contained one or more predicted regions encoding phage-associated genes, indicating the presence of prophage-derived sequences. PHASTER identified intact prophages in DFU04_10 and DFU13_08. DFU15_01 contained no region classified as intact; however, one predicted region was relatively large (∼43.6 kb) and contained multiple phage-associated genes, including genes encoding an integrase, lysin and capsid-associated proteins. This region was therefore considered a candidate functional prophage despite its classification as incomplete. Based on these analyses, DFU04_10, DFU13_08 and DFU15_01 were selected for experimental induction.

The three candidate strains were treated with mitomycin C (MitC), and cultures were monitored for 36 hours by measuring OD₆₀₀ using a LogPhase 600 plate reader (Figure 2). In the ATCC 29328 control strain, MitC exposure caused a modest reduction in overall growth, but no sudden decrease in OD₆₀₀ was observed. In contrast, all three DFU isolates showed a characteristic induction response. After an initial rise in OD₆₀₀, culture turbidity dropped sharply within 6 hours of MitC treatment, with the extent of the decline increasing with MitC concentration. These responses, together with the subsequent recovery of phage particles from the induced lysates, were consistent with prophage induction and host-cell lysis. Phages recovered from DFU04_10, DFU13_08 and DFU15_01 were subsequently designated Ranni, Malenia and Miquella, respectively.

**Figure 2.**
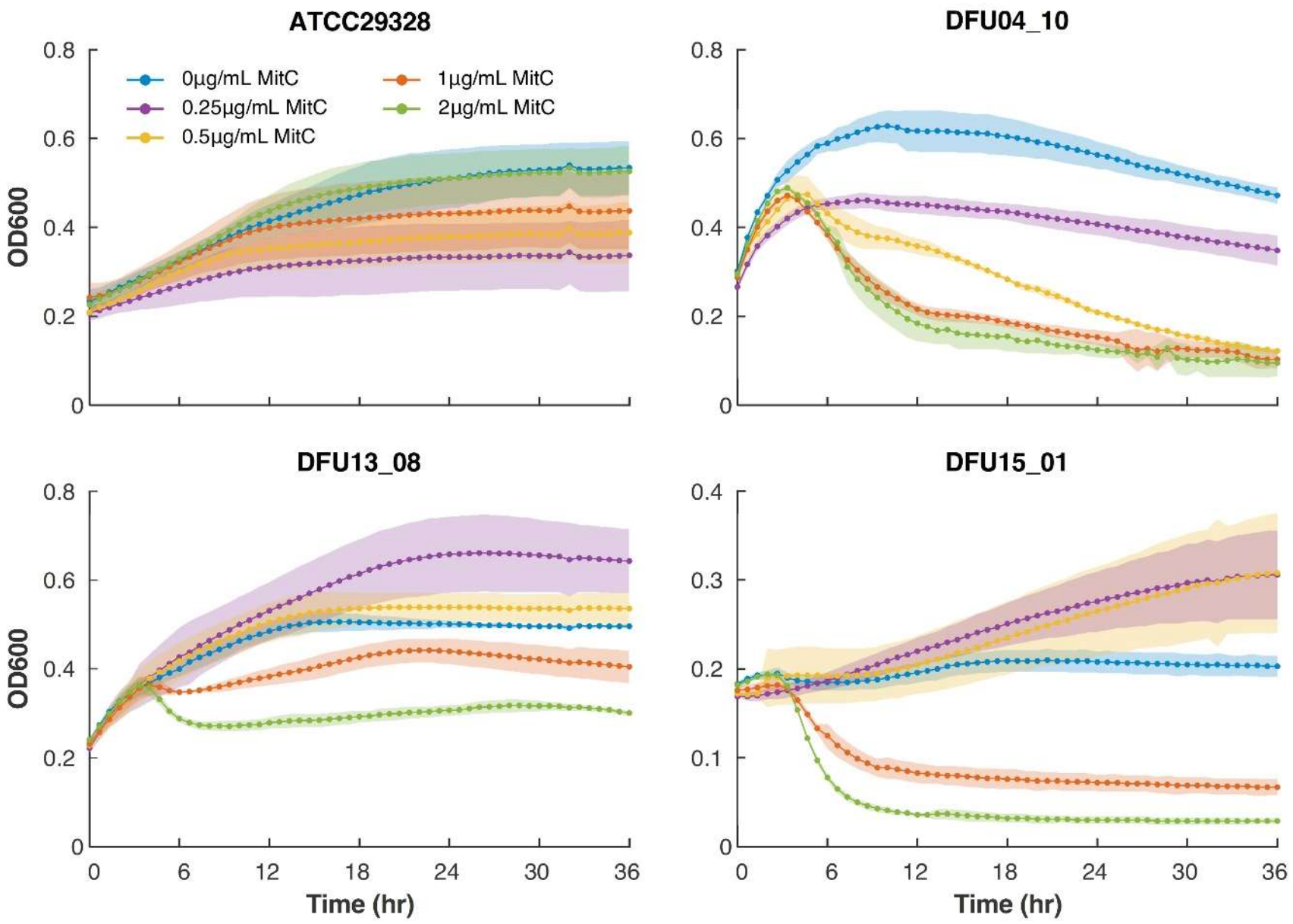
Mitomycin C induction of prophages in clinical *Finegoldia magna* isolates. Growth curves of ATCC 29328 and three clinical isolates (DFU04_10, DFU13_08, DFU15_01) exposed to 0, 0.25, 0.5, 1 or 2 µg/mL mitomycin C (MitC). Cultures were grown anaerobically at 37 °C, and OD_600_ was measured at 40-min intervals for 36 h using a LogPhase 600 plate reader. ATCC 29328 ATCC 29328 showed no rapid decline in OD600, whereas the three DFU isolates exhibited MitC-dependent declines following an initial growth phase, consistent with prophage induction and host-cell lysis. Data represent mean ± SD (shaded area) from four technical replicates.

To further assess the prophage content of the *F. magna* genomes, the strains were subsequently analysed using PHASTEST (35) (Table S3). PHASTEST predicted intact prophage regions in four strains: DFU04_10, DFU13_08, DFU14_02 and DFU15_01. The intact prophages previously identified in DFU04_10 and DFU13_08 remained classified as intact, while candidate regions in DFU04_10, DFU14_02 and DFU15_01 that were classified as questionable or incomplete by PHASTER were classified as intact by PHASTEST. Notably, the regions corresponding to Ranni, Malenia and Miquella were all classified as intact by PHASTEST, consistent with their experimental induction.

### Morphological and genomic characterization of *F. magna* phages

Mitomycin C (MitC) induction yielded three tailed bacteriophages that were visualised by transmission electron microscopy (TEM) (Figure 3). Key morphological and genomic characteristics of the three phages are summarised in Table S4. Ranni and Miquella exhibited long, flexible tails consistent with siphovirus-like morphology. In contrast, phage Malenia displayed a rigid tail structure characteristic of a myovirus-like morphology. To our knowledge, these phages represent the first bacteriophages experimentally recovered and characterized from *Finegoldia magna*.

**Figure 3.**
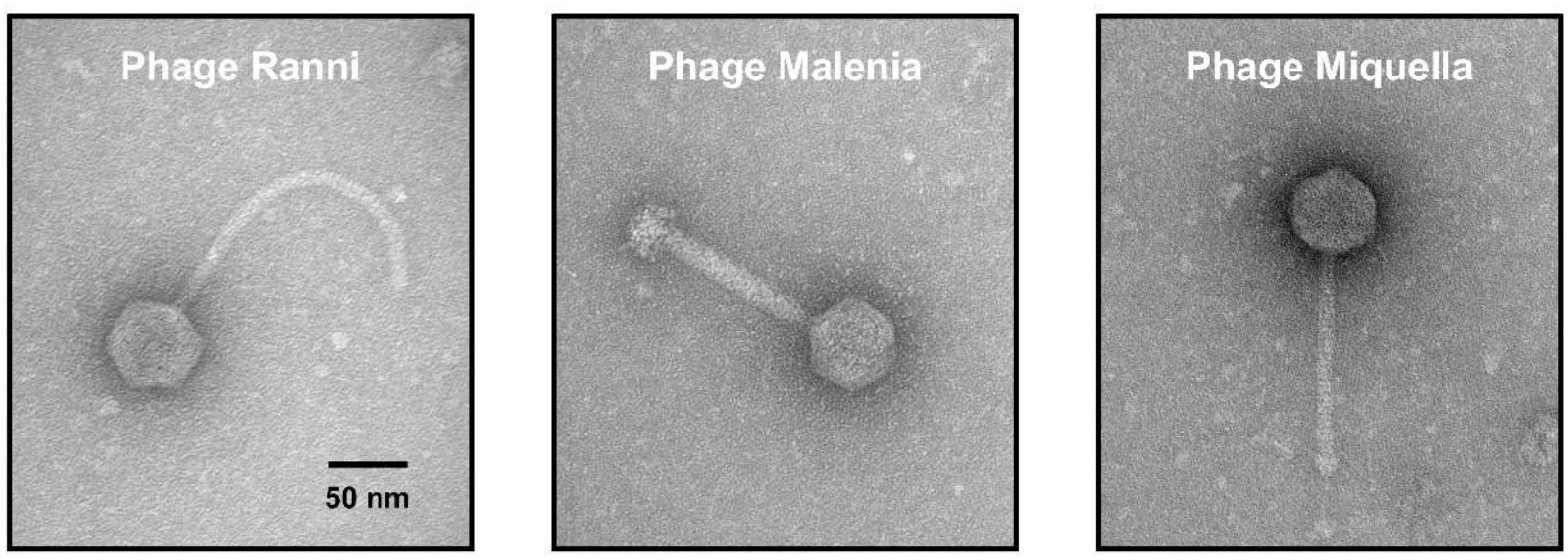
Negative-stain transmission electron micrographs of *F. magna* phages Ranni, Malenia and Miquella. Images were captured at 68,000x magnification. The 50 nm scale bar applies to all images.

Phage DNA was prepared from the induced lysates and sequenced using Nanopore long-read sequencing. The assembled genomes ranged from 36.3 to 39.6 kb, with GC contents of 31.0–34.6%, broadly similar to those of their *F. magna* hosts. Genome annotation using Pharokka v1.4.0 (36) revealed a modular organisation typical of temperate bacteriophages, with predicted genes associated with DNA packaging, capsid and tail morphogenesis, lysis–lysogeny regulation, and DNA replication (Figure 4). Putative chromosomal attachment sites (*attB*) and their conserved core sequences were identified by comparing the prophage-flanking regions in each lysogenic host with the corresponding unoccupied loci in other *F. magna* genomes (Figure S1). All three phages encoded tyrosine-family integrases. Screening for the presence of antibiotic resistance genes, toxins and virulence-associated genes, performed as part of the Pharokka annotation, detected no matches to the CARD (37) or VFDB (38) databases in any of the three phage genomes.

**Figure 4.**
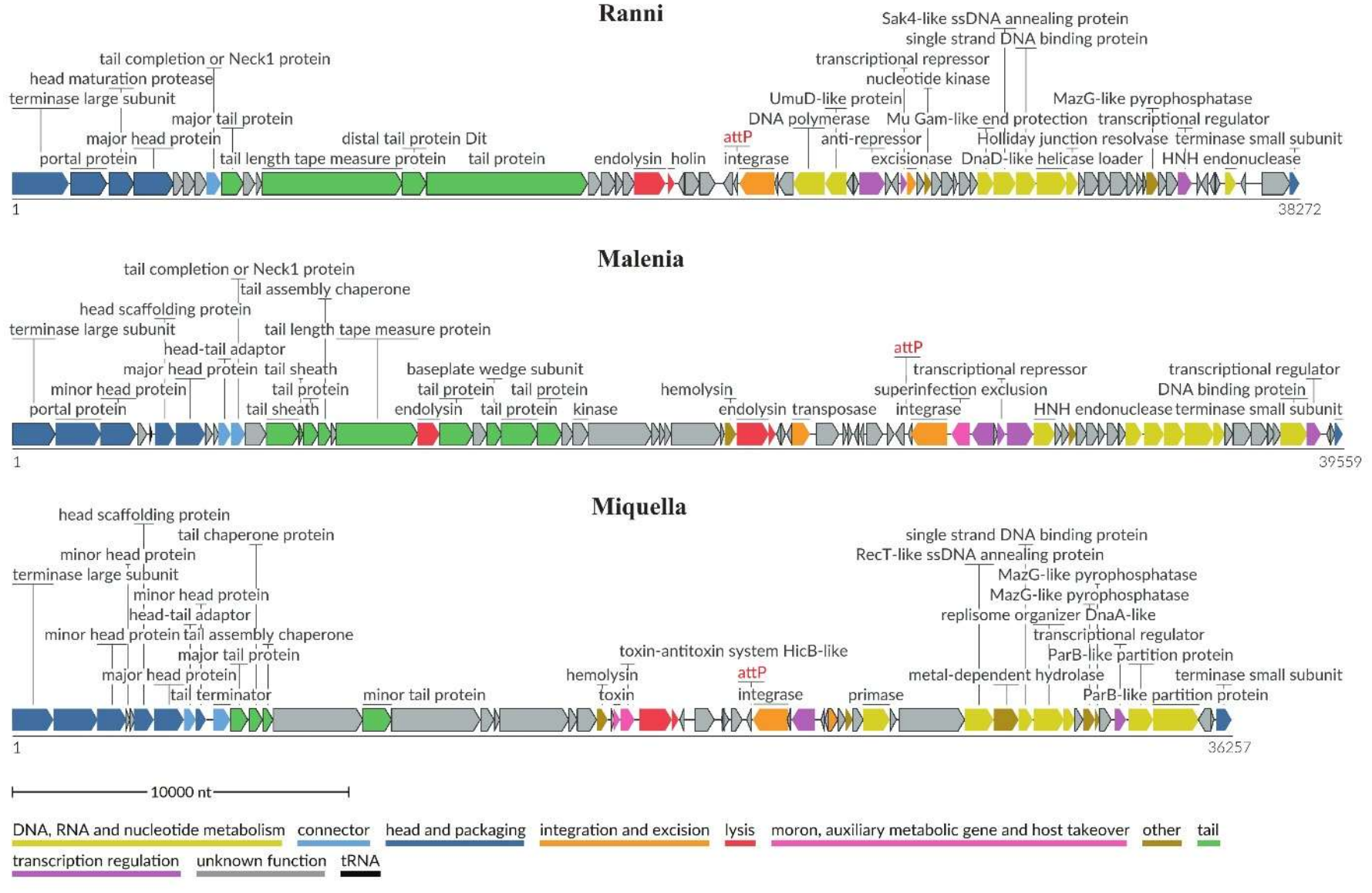
Genome organisation of the *F. magna* phages Ranni, Malenia and Miquella. Coding sequences were annotated using Pharokka (36) and visualised using LoVis4u (60). Arrows indicate predicted coding sequences and their transcriptional orientations, and colours correspond to the functional categories shown in the key. Predicted phage attachment sites (*attP*) are indicated in red. Scale bar, 10 kb.

Phylogenetic analysis of the large terminase subunit with reference phages possessing characterised packaging strategies suggested distinct DNA-packaging mechanisms among the three phages. Ranni clustered with phages using cohesive-end (*cos*) packaging, Malenia with phages using a headful-packaging mechanism, and Miquella with phages possessing short direct terminal repeats (DTRs). These divergent inferred packaging strategies further support the genomic diversity among the three *F. magna* phages.

BLASTn searches against the NCBI core nucleotide database identified no close complete-genome matches for Ranni, Malenia or Miquella (Table S5). In virus-restricted searches, the highest-coverage matches were partial metagenome-derived viral sequences, covering 47.3%, 63.8% and 42.1% of the Ranni, Malenia and Miquella genomes, respectively. Unrestricted searches identified extended similarity between Ranni and Malenia and regions within the chromosomes of *F. magna* strains LaCa_230 and WGS1513, respectively, consistent with the presence of related prophages. In contrast, Miquella showed only limited similarity to prophage-associated regions in available *F. magna* genomes.

Despite these partial similarities, no close complete reference genome was identified for any of the three phages. Given the limited representation of phages infecting obligate anaerobes in current databases, none of the three *F. magna* phages could be confidently assigned to an existing genus recognised by the International Committee on Taxonomy of Viruses (ICTV).

### Activity of mitomycin C-induced phages against *F. magna* strains

To assess the host range of the three inducible *F. magna* phages, phage infection time-course assays were performed against ATCC 29328 and all 11 clinical isolates (Figure 5). Phage Ranni, induced from DFU04_10, exhibited the broadest activity and inhibited or lysed 8 of the 12 strains tested (67%). Ranni did not inhibit DFU04_10, the lysogenic strain from which it was induced, consistent with superinfection immunity conferred by the resident prophage. In contrast, Malenia and Miquella showed little to no lytic activity, with growth curves that closely matched the no-phage controls. A noticeable exception was DFU14_02, in which Miquella caused a modest delay in early growth before the culture recovered. These findings highlight marked differences in growth-inhibitory activity and apparent host range among the three inducible prophages.

**Figure 5.**
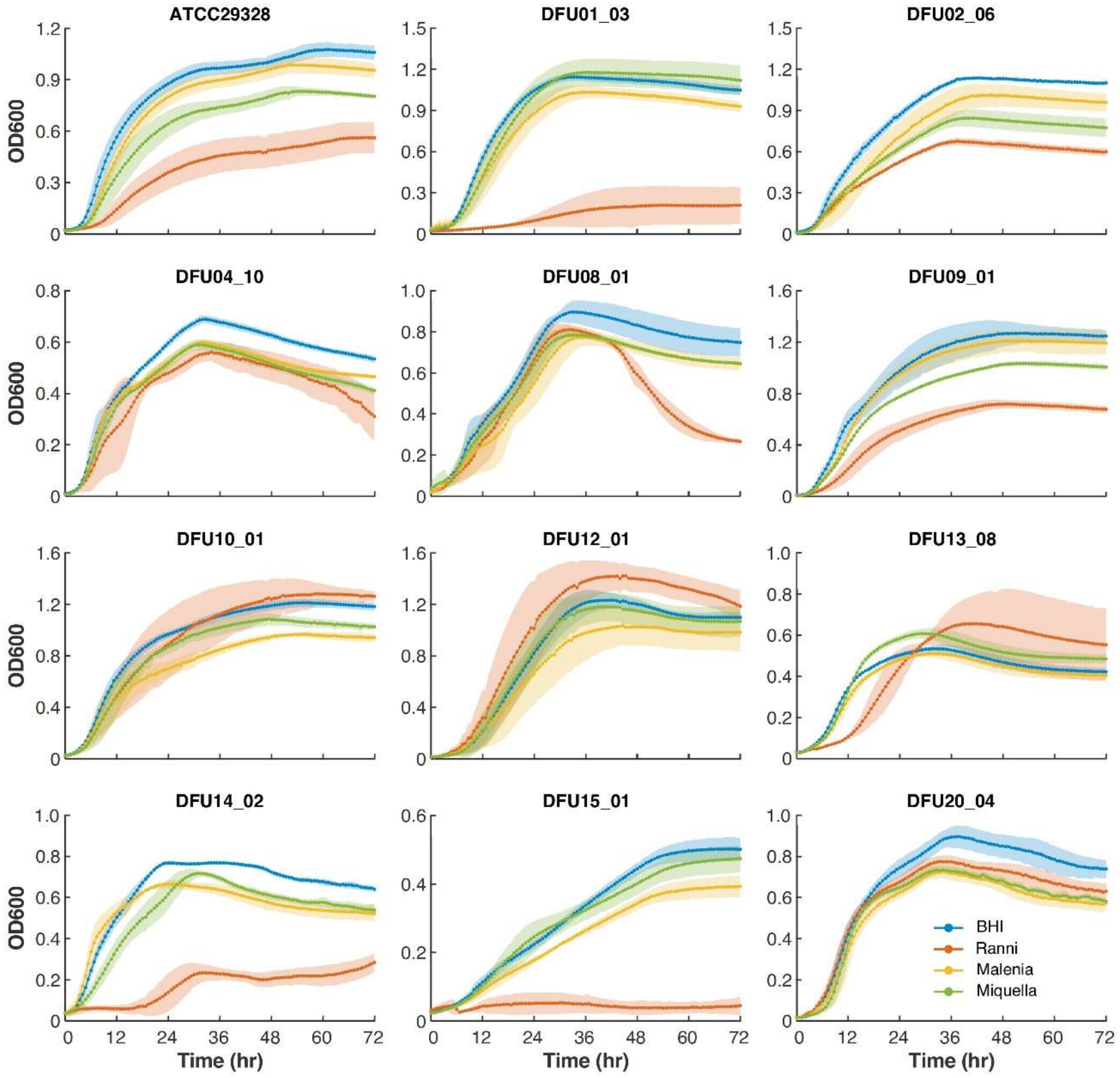
Activity of mitomycin C-induced phages against *F. magna* strains. Clinical isolates of *F. magna* were cultured in the presence of Ranni, Malenia or Miquella bacteriophages or with Brain Heart Infusion (BHI) media as a no phage control. Bacterial growth was monitored by measuring OD600 at 40-minute intervals for a duration of 72 hours. The data represent the mean ± SD and are representative of results from at least 4 independent experiments. Error bars are depicted as shaded areas.

### Miquella establishes lysogeny in *F. magna* DFU14_02

Given the host-range results, Miquella was of particular interest because it caused an early growth delay in DFU14_02 followed by culture recovery, rather than sustained lysis (Figure 5). DFU14_02 also carries an intact phage attachment site (*attB*) (Figure S1), suggesting that Miquella might be able to integrate into the DFU14_02 genome. We therefore examined whether Miquella was able to establish lysogeny in this strain. When the time-course assay was repeated with a higher-titre lysate, Miquella again caused an early growth delay followed by recovery (Figure 6A). Three of 12 colonies recovered after phage exposure were PCR-positive for Miquella, consistent with lysogen formation.

**Figure 6.**
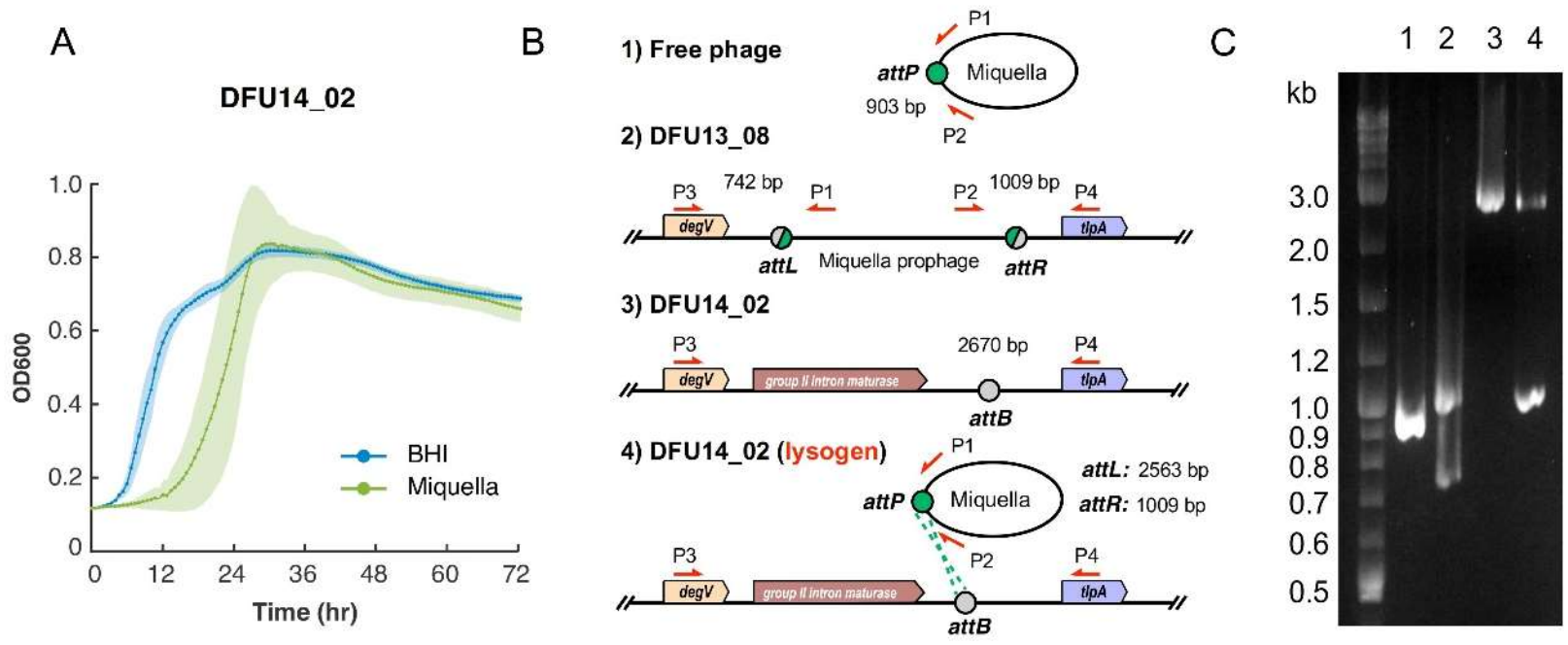
Verification of Miquella lysogeny in *F. magna* DFU14_02. (A) Growth of DFU14_02 diluted 1:500 and exposed to Miquella lysate or BHI media as the no-phage control. The lower bacterial inoculum increased the phage-to-bacterium ratio relative to the standard infection assay. Miquella caused an early growth delay followed by recovery. Data are the mean ± SD of four technical replicates. (B) Schematic of the diagnostic strategy used to distinguish free phage (*attP*), uninfected DFU14_02 (*attB*) and lysogens (*attL* and *attR*). In DFU14_02, the *degV* gene is separated from *attB* by a group II intron maturase gene, which increases the sizes of PCR products derived from *attB* and *attL*. Expected products for each attachment sites are indicated. Diagrams are not drawn to scale. (C) PCR verification of integration. Lane 1: *attP* band amplified from Miquella lysate. Lane 2: *attL* and *attR* products from original DFU15_01 lysogen. Lane 3: *attB* amplicon from DFU14_02 prior to phage infection. Lane 4: *attL* and *attR* products from DFU14_02 colonies recovered after Miquella exposure, confirming successful phage integration.

To verify chromosomal integration, four diagnostic primers were designed to distinguish the phage attachment site (*attP*), the unoccupied bacterial attachment site (*attB*) and the recombinant junctions formed upon integration (*attL* and *attR*) (Figure 6B). In a non-lysogenic strain, only the *attB* product is detected. Following integration, recombination between *attP* and *attB* generates the *attL* and *attR* junctions, producing two diagnostic PCR products. The PCR results are shown in Figure 6C. Phage lysate yielded a single *attP* product, as expected for free Miquella DNA (lane 1). DNA from DFU15_01, the strain from which Miquella was originally induced, produced *attL* and *attR* products, confirming its lysogenic configuration (lane 2). Uninfected DFU14_02 yielded the expected *attB* product (lane 3), whereas the PCR-positive colonies recovered after Miquella exposure produced the expected *attL* and *attR* products (lane 4).

The banding pattern of the DFU14_02 lysogen differed from that of DFU15_01 because DFU14_02 carries a group II intron maturase gene between *degV*, where one of the primers binds, and *attB*. Consequently, the *attL* product generated following Miquella integration is substantially larger in DFU14_02, whereas the *attR* product remains unchanged. The intron maturase gene therefore provides a strain-specific size marker that distinguishes the newly generated DFU14_02 lysogen from the original DFU15_01 lysogen. Detection of both junctions at the expected sizes confirms integration of Miquella into the DFU14_02 genome. Together, these results demonstrate that Miquella phage induced from one patient isolate can successfully establish lysogeny in a different patient isolate.

### Phage Ranni endolysin is active against some *Finegoldia* isolates

The prophage regions identified in *F. magna* and other Gram-positive anaerobic cocci isolated in this study encoded several putative peptidoglycan hydrolases. Gram-positive bacteria lack an outer membrane, allowing externally applied endolysins to access and cleave the exposed peptidoglycan. This weakens the cell wall and can result in osmotic lysis and bacterial death (39). Eight predicted endolysins were selected for functional screening. These included proteins from prophage regions in *F. magna*, *Anaerococcus murdochii*, *Peptoniphilus grossensis* and *Peptoniphilus harei* (Table S6). The candidates represented three predicted catalytic classes: amidases, glycosidases and an NlpC/P60 endopeptidase. Some also contained predicted CW_7 or bacterial SH3 cell-wall-binding domains.

Candidate genes were expressed using a chemically inducible *E. coli* expression and lysis system, and the filtered lysates tested against ATCC 29328 and the 11 clinical *F. magna* isolates (Methods). Lysate prepared from the corresponding empty-vector strain was included as a matched control. The effects were dependent on both the candidate endolysin and the *F. magna* strain, and none of the lysates uniformly inhibited all isolates. Across the screening experiments, LysRanni-containing lysate reduced culture turbidity over the 72-h assay relative to the matched empty-vector control in 11 of the 12 strains tested (Figure S2). LysRanni is a predicted Amidase_3 endolysin encoded by phage Ranni and was selected for further investigation.

To examine how starting culture density of the target bacteria influenced the response, LysRanni-containing lysate and the matched control were tested using undiluted cultures and cultures diluted 1:5, 1:25 or 1:125 into fresh medium (Figure S3). Under the 1:25 condition presented in Figure 7, LysRanni-containing lysate produced sustained growth inhibition of several isolates over 72 h (Figure 7). The effects were strongest for DFU02_06, DFU04_10, DFU13_08 and DFU15_01, whereas little or no inhibition was observed for DFU08_01, DFU10_01 and DFU12_01. Notably, DFU04_10, the lysogenic strain from which Ranni was induced, was not inhibited by intact Ranni phage (Figure 5) but was susceptible to the LysRanni-containing lysate (Figure 7). This difference is consistent with LysRanni acting directly on the cell wall and thereby bypassing the superinfection immunity conferred by the resident Ranni prophage.

**Figure 7.**
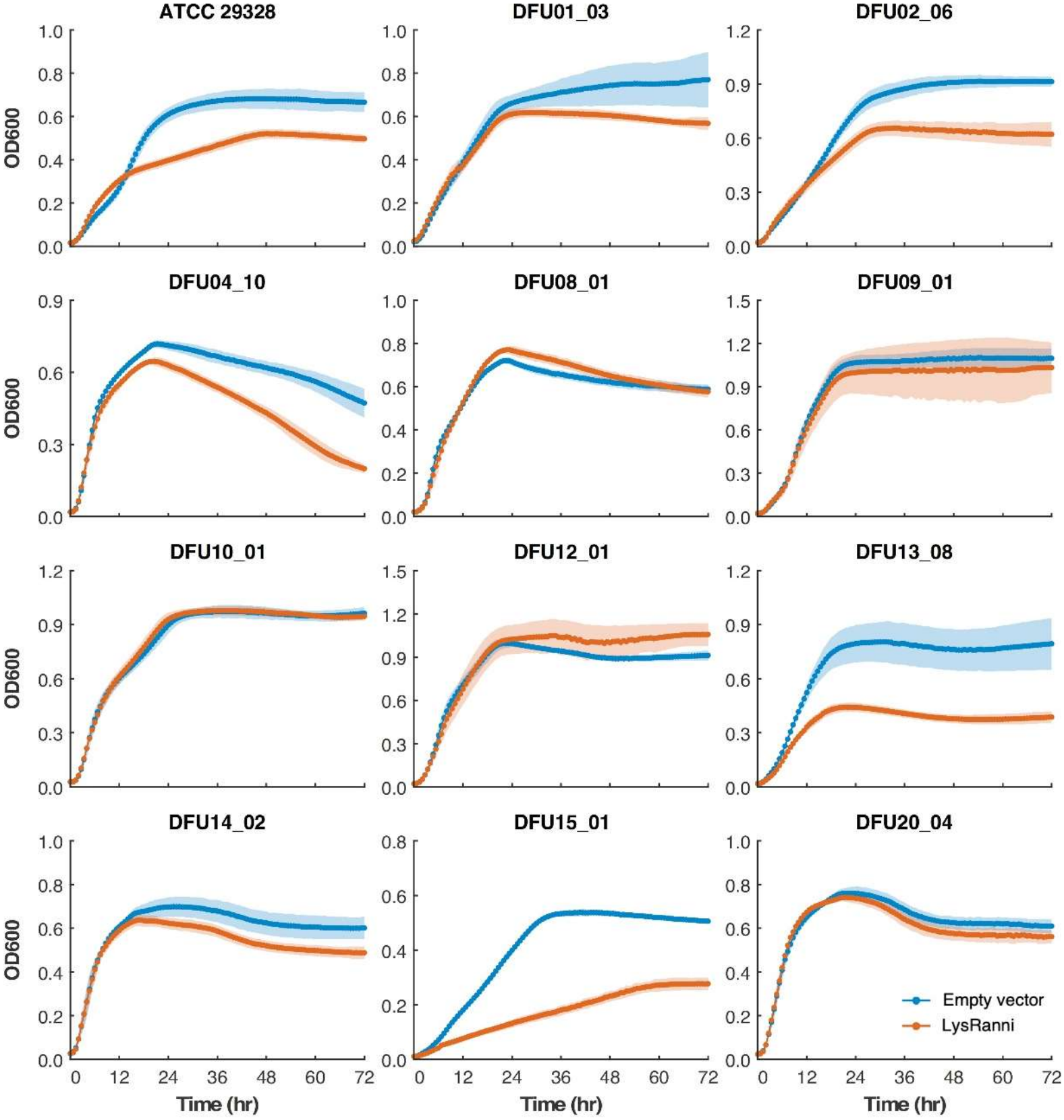
Activity of LysRanni lysate against *Finegoldia magna* strains. Growth of *F. magna* ATCC 29328 and 11 clinical isolates following addition of LysRanni-containing lysate or matched empty-vector lysate. Cultures were diluted 1:25 into fresh medium before lysate addition, and OD600 was monitored for 72 h. Lines and shading represent the mean ± SD of four technical replicates, from one of two independent experiments.

Because endolysin expression and solubility are not measured directly in this screen, the results reflect the activity of the filtered lysate rather than that of a defined concentration of purified enzyme. Nevertheless, the reproducible differences from the matched empty-vector lysate supported the prioritisation of LysRanni as the leading endolysin candidate from this screen.

## DISCUSSION

This study focussed on the isolation of anaerobic bacteria associated with diabetes-related foot ulcers, finding that *Finegoldia magna* was the most frequently isolated species. We report the first isolation and characterisation of bacteriophages infecting this species and describe their morphology, genomic organisation, inferred packaging mechanisms and interactions with a panel of clinical isolates. We further demonstrate that Miquella, one of the recovered phages, can establish lysogeny in a second *F. magna* isolate, and show that LysRanni, a prophage-derived endolysin, inhibits the growth of multiple *F. magna* strains. Together, these findings expand the limited understanding of phages infecting obligate anaerobes and highlight the potential of these phages as sources of antimicrobial enzymes.

Because the primary focus of this study was *F. magna*, an obligate anaerobe (15), all culture workflows were performed under anaerobic conditions. This approach inevitably favoured the recovery of obligate and facultative anaerobic species and likely contributed to the high prevalence of *F. magna*, *Peptoniphilus*, and *Anaerococcus* among culture-positive samples (Table S1). Nonetheless, a diverse array of facultative pathogens was also isolated, consistent with the well-documented polymicrobial nature of diabetes-related foot ulcers (8). The frequent recovery of *F. magna* agrees with earlier work identifying it as a recurrent and clinically relevant organism in chronic wounds (8, 10). Its co-existence with facultative anaerobes in biofilm communities (11) may contribute to persistence, immune evasion and delayed wound healing.

To our knowledge, no bacteriophages infecting *F. magna* had been experimentally isolated and characterised before this study. We did not recover phages directly from the wound samples, possibly because of low phage abundance and the challenges of culturing *F. magna* for phage isolation. Indeed, only a small number of phages infecting obligate anaerobes have been characterised, and many reported examples infect gut-resident genera such as *Clostridium*, *Bacteroides*, and *Desulfovibrio* (40–42). Despite the unsuccessful direct isolation attempts, mitomycin C induction recovered three distinct phages from lysogenic *F. magna* isolates. Together with a recent culture-based study that recovered diverse temperate phages from human gut bacterial isolates through experimental prophage induction (43), these findings support induction as an effective route for accessing phage diversity associated with fastidious anaerobic bacteria. At least one prophage-associated region was predicted in each *F. magna* genome examined (Table S3), suggesting that temperate phages are widespread in this species. Prophages are known to modulate host physiology in other bacterial species (44, 45), including *Staphylococcus aureus* (46), raising the possibility that prophage carriage also contributes to phenotypic variation in *F. magna*.

Ranni, Malenia and Miquella phage differed substantially in genome sequence, morphology, inferred packaging strategy and activity against the clinical isolate panel (Figures 3–5; Table S4 and S5). Their siphovirus- and myovirus-like morphologies, distinct inferred packaging strategies and absence of close genome matches illustrate the genomic and biological diversity of phages associated with *F. magna*. Ranni displayed the broadest growth-inhibitory activity, whereas Malenia and Miquella had comparatively limited effects under the conditions tested. The successful generation of a Miquella lysogen in DFU14_02 demonstrates that Miquella can integrate into a second *F. magna* host (Figure 6). The different responses of the strains to phage exposure could reflect variation in receptor recognition, intracellular defence systems or superinfection immunity. By contrast, compatibility between the phage and bacterial attachment sites would specifically influence lysogen formation. The putative Ranni *attB* sequence was disrupted in nearly all clinical isolates examined (Figure S1), suggesting that sequence variation at this site may limit Ranni integration without necessarily preventing phage-mediated growth inhibition.

Temperate phages are generally unsuitable for direct therapeutic administration because of their capacity for lysogeny and potential involvement in horizontal gene transfer (29). Their endolysins may nevertheless provide useful antimicrobial molecules. In Gram-positive bacteria, externally applied endolysins can access exposed peptidoglycan without requiring phage adsorption, genome delivery or replication (39). This distinction was evident for DFU04_10: the resident Ranni prophage was associated with resistance to infection by intact Ranni (Figure 5), consistent with superinfection immunity, whereas the strain remained susceptible to the LysRanni lysate (Figure 7). Thus, a phage-derived lytic enzyme may retain activity against strains protected from the corresponding intact phage.

Screening of eight predicted endolysins revealed candidate- and strain-dependent effects. LysRanni was prioritised because the corresponding lysate inhibited growth across most of the *F. magna* strain panel (Figure S2). LysRanni is also encoded by Ranni, the phage with the broadest apparent host range among those recovered in this study. Additional time-course assays showed sustained inhibition of several isolates, although the magnitude of the response varied with strain and starting culture density (Figure 7 and S3). The strain-to-strain variation may reflect differences in cell-wall composition or accessibility of the peptidoglycan substrate, both of which can influence endolysin binding and lytic activity (47, 48). The effect of starting culture density could reflect changes in the ratio of lysate components to bacterial cells, as well as growth-state-dependent differences in susceptibility to endolysin activity.

Several limitations should be considered when interpreting the phage experiments. *F. magna* is highly sensitive to oxygen exposure, restricting manipulations outside the anaerobic workstation. Its slow growth and formation of thin lawns also make plaques difficult to visualise. The absence of any known positive-control phage further hindered optimisation of infection assays. In the absence of countable plaques, phage titres and multiplicities of infection could not be determined reliably, and classical measurements such as adsorption rate, latent period and burst size were not feasible. These constraints probably contributed to experimental variability and limit quantitative comparisons among the three phages.

The endolysin experiments were intended as an initial functional screen and have additional limitations. The candidate proteins were tested in crude, filtered *E. coli* lysates, and their expression, abundance and solubility were not directly verified. The matched empty-vector lysate controls for background effects associated with the engineered expression strain and prophage-induction system, but the amount of soluble LysRanni and its specific activity could not be determined. Changes in culture turbidity do not directly measure bacterial viability. The present results therefore identify LysRanni as a candidate for purification and biochemical characterisation but do not establish its therapeutic efficacy.

Overall, this study demonstrates that *F. magna* naturally harbours inducible prophages with diverse genomic and biological properties. The recovery of the first experimentally characterised *F. magna* phages, demonstration of Miquella lysogen formation and identification of a LysRanni-containing lysate that inhibited multiple clinical isolates extend current knowledge of phage–host interactions in this medically important anaerobe. These phages and their encoded enzymes provide a foundation for investigating phage-derived approaches against *F. magna*. The phage genomes also provide templates for future engineering, including the construction of obligately lytic derivatives and modification of host-range determinants to broaden activity (49, 50). Such approaches may be particularly relevant where antimicrobial resistance and polymicrobial biofilm formation complicate conventional treatment.

## METHODS

### Sample collection and identification

Swab samples were obtained from 20 DFU patients presenting to the Multi-Disciplinary Diabetic Foot (MDF) Clinic at The Queen Elizabeth Hospital, Adelaide, between February and March 2023. One participant later withdrew, and all associated data were excluded from the study. Ethics approval was granted by the Central Adelaide Local Health Network (CALHN) Human Research Ethics Committee (#14603), and written informed consent was obtained prior to sample collection.

After cleaning and debriding the wound, two swabs were collected from each participant using the Levine technique (51). One swab was placed into Liquid Amies solution (Sigma Transwab, MWE, UK), sealed in an anaerobic bag containing an AnaeroGen atmosphere-generating sachet (Thermo Fisher Scientific, USA), and transferred to an anaerobic workstation within 2 hours. Serial dilutions (undiluted to 10⁻⁴) were plated onto tryptic soy agar (TSA) (Oxoid, Australia) supplemented with 5% defibrinated sheep blood and incubated anaerobically at 37 °C for 3 days. Colonies with distinct morphologies were re-streaked and incubated anaerobically at 37 °C for 1–3 days before identification by matrix-assisted laser desorption ionization–time of flight (MALDI-TOF) mass spectrometry (Bruker Australia).

The second swab was vortexed in 4 mL Brain Heart Infusion (BHI) broth (Bacto, Australia) to disperse the material, passed through a 0.2 µm filter, and used for bacteriophage isolation.

### Bacterial growth condition

To establish consistent growth conditions for *F. magna*, ATCC 29328 was obtained from the American Type Culture Collection (ATCC). Cultures were routinely grown on TSA supplemented with 5% defibrinated sheep blood (Thermo Fisher Scientific) or in brain heart infusion (BHI) broth supplemented with 0.2% Tween 80 (Sigma Aldrich, USA). Under these conditions, the estimated doubling time of *F. magna* is approximately 3 h. All clinical isolates were cultured using the same media and maintained under strict anaerobic conditions within an anaerobic workstation.

### Mitomycin C induction of prophages

Single colonies of *F. magna* were inoculated into BHI + 0.2% Tween 80 and grown anaerobically at 37 °C for 4 days without shaking. Cultures were diluted 1:5 into fresh medium, incubated anaerobically for a further 24 h, then diluted 3:5 and dispensed (250 µL/well) into a 96-well plate containing mitomycin C at final concentrations of 0, 0.25, 0.5, 1, and 2 µg/mL (quadruplicate wells). Plates were sealed with a gas-impermeable optical film (Microseal ‘B’, Bio-Rad, USA) inside an anaerobic workstation and transferred to a LogPhase 600 plate reader (Agilent, USA). Cultures were incubated at 37 °C with shaking at 500 rpm, and OD₆₀₀ readings were collected every 40 min for 36 h. Media-only wells (BHI + 0.2% Tween 80) were used for background subtraction prior to analysis.

### Preparation of phage lysates

Phage lysates were generated using the same culture and induction procedure described above, except that all wells in the 96-well plate were uniformly exposed to 2 µg/mL mitomycin C. After 36 h of incubation, the plate seal was removed and lysates from all wells were pooled, centrifuged at 3,220 × g for 15 min, and the clarified supernatant was filtered through a 0.2 µm membrane. Filtered lysates were stored at 4 °C until use.

### Preparation of endolysin-containing lysates

Candidate endolysin genes were cloned into the pZS45up_186pJ plasmid, downstream of the bacteriophage 186 pJ promoter and introduced into an engineered *E. coli* strain carrying a modified phage 186 prophage. The strain contains a chromosomal cumate-inducible Tum expression module.

Cumate-induced production of Tum initiates prophage induction, during which the phage 186 transcriptional activator B activates pJ-dependent expression of the cloned endolysin. Prophage induction also causes host-cell lysis and release of the expressed protein into the culture lysate. The modified prophage lacks the *cos* packaging site, preventing the production of infectious phage particles.

Cultures of each engineered *E. coli* strain were grown to an OD₆₀₀ of approximately 0.4, induced with cumate at a final concentration of 120 µM and incubated at 37 °C for 2 h. Following cell lysis, the preparations were passed through a 0.2 µm filter to remove intact cells and large cellular debris. A control lysate was prepared in parallel using the same engineered strain carrying pZS45up_186pJ without an endolysin insert.

### Phage and endolysin time-course assays

Single colonies of *F. magna* were grown anaerobically in BHI supplemented with 0.2% Tween 80 at 37 °C for 4 days. Cultures were diluted 1:5 into fresh medium and incubated anaerobically for a further 24 h before use.

For phage infection assays, cultures were diluted 1:100, and 200 µL of diluted culture was combined with 50 µL of phage lysate in a 96-well plate in quadruplicate. Parallel control wells received 50 µL of BHI instead of phage lysate. To examine Miquella-mediated lysogen formation in DFU14_02, the bacterial culture was diluted 1:500 while the volume of Miquella lysate remained unchanged, thereby increasing the phage-to-cell ratio.

For the initial endolysin screen, *F. magna* cultures were prepared as described above but were not diluted further after the additional 24-h incubation. Each well contained 200 µL of culture and 50 µL of filtered candidate endolysin-containing lysate or matched empty-vector lysate. For subsequent LysRanni assays, cultures were tested without further dilution or after 1:5, 1:25 or 1:125 dilution into fresh medium. The 1:25 condition is presented in Figure 7, and the complete dilution series is presented in Figure S3.

All plates were sealed with a gas-impermeable optical film inside the anaerobic workstation and transferred to a LogPhase 600 plate reader. Cultures were incubated at 37 °C with shaking at 500 rpm, and OD₆₀₀ was measured every 40 min for 72 h. Media-only wells were included on each plate, and their measurements were used for background correction.

For the endolysin screen, the area under the OD₆₀₀–time curve (AUC) was calculated separately for each well over 72 h using the trapezoidal rule. For each pair of consecutive readings, the mean of the two OD₆₀₀ values was multiplied by the 40-min interval (40/60 h), and the resulting values were summed across the assay. Growth AUC reduction was calculated as 100 × [1 − (mean candidate-lysate AUC/mean matched-control AUC)]. Where a candidate was examined in more than one experiment, the combined value was the unweighted mean of the within-experiment AUC reductions. Technical replicates were not treated as independent biological experiments.

### DNA extraction and Nanopore sequencing

All bacterial strains were grown anaerobically in BHI + 0.2% Tween 80 for 3 days at 37°C and harvested by centrifugation. Genomic DNA was extracted using the DNeasy Blood & Tissue Kit (Qiagen, Germany) as per the manufacturer’s instructions. Phage DNA was extracted using the Phage DNA Isolation Kit (Norgen Biotek Corp, Canada). Nanopore sequencing libraries were prepared with the SQK-RBK114.96 Rapid Barcoding Kit and sequenced on a GridION using an R10.4.1 flow cell (Oxford Nanopore, UK). Reads were base called and demultiplexed with Guppy v4.2.0 in super-accurate (SUP) mode.

### Genome assembly and bioinformatic analysis

*De novo* assembly of bacterial and phage genomes was performed with Flye v2.9.2-b1786 (52) using the Dragonflye v1.0.5 pipeline (Robert A. Petit III, Wyoming Public Health Laboratory). Bacterial genomes were annotated using Bakta v1.10.1 (db5.1.0) (53), and sequencing and annotation statistics are summarized in Table S2. Ribosomal Multilocus Sequence Typing (rMLST) (54) was used to confirm all *F. magna* isolates at the species level, and average Nucleotide Identity (ANI) was calculated with FastANI v1.34 (55).

Phage genomes were annotated using Pharokka v1.4.0 (36), including screening against the Comprehensive Antibiotic Resistance Database (CARD) (37) and Virulence Factor Database (VFDB) (38). DNA-packaging strategies were inferred by phylogenetic analysis of the predicted large terminase subunits. Terminase sequences were aligned with a curated reference set from phages with experimentally characterised packaging strategies compiled by Merrill et al. (56).

Proteins annotated as putative endolysins or peptidoglycan hydrolases were selected from predicted prophage regions in *F. magna* and other Gram-positive anaerobic cocci isolated in this study. Protein-domain architectures were analysed using InterProScan (57). Sequence similarity was assessed by BLASTp against the NCBI ClusteredNR database. Eight candidates containing recognised catalytic domains associated with peptidoglycan hydrolysis were retained for functional screening. Their sources, predicted catalytic and cell-wall-binding domains, and highest-scoring annotated homologues are summarised in Table S6.

### Genome sequences

Information about the genomes used in this study can be found in Supplementary Table 2. The GenBank accession numbers for the genome sequences of the eleven clinical isolates are provided below. Additionally, fourteen genomes of *F. magna* strains that have previously been sequenced were included for comparative purposes. These include three ATCC strains: ATCC 29328 (AP008971, AP008972), ATCC 53516 (NZ_ACHM00000000), and ATCC 15794 (NZ_QGTH01000001); one clinical isolate from a scrotal abscess isolated in Sweden: ALB8 (NZ_JDVC00000000); and ten *F. magna* isolates from orthopaedic joint implant-associated infections in Sweden: 07T609 (NDYJ00000000), 08T492 (NDYI00000000), 09T408 (NDYH00000000), 09T494 (NDYG00000000), 12T272 (NDYF00000000), 12T273 (NDYE00000000), 12T306 (NDYD00000000), CCUG54800 (NDYC00000000), T151023 (NDYB00000000), and T160124 (NDYA00000000). GenBank accession numbers for the *F. magna* strains isolated in this study are provided in Table S2.

### Phylogenetic analysis

A phylogenetic tree was constructed using de novo assembled *F. magna* genomes from this study as well as genomes retrieved from GenBank (see above), employing the kSNP4.1 software package (58) with a k-mer size of 21 (i.e., each putative SNP is flanked by 10 bases on each side). Of the 260,888 SNPs identified, 24,263 were present in at least 80% of all genomes and were used to construct the phylogenetic tree via the maximum parsimony method. The final tree diagram was visualized using the Molecular Evolutionary Genetics Analysis (MEGA) software, version 11 (59).

### Transmission electron microscopy

Crude cell lysates obtained following mitomycin C induction were passed through a 0.2 µm filter. A 5 µL aliquot was applied to a carbon-coated copper grid (ProSciTech Pty Ltd, Australia) and blotted for 1 minute. The grid was then washed twice with 5 µL sterile water. Negative staining was performed by applying 5 µL of 2% uranyl acetate and blotting after 30 seconds. Prepared grids were imaged using a FEI TECNAI G2 Spirit transmission electron microscope (FEI Technologies Inc., USA) operated at 120 kV, with images acquired at 68,000× magnification.

### Diagnostic PCR

To confirm Miquella integration in DFU14_02, a multiplex diagnostic PCR was performed using four primers designed to detect *attP*, *attB*, *attL*, and *attR* junctions (P1–P4: CCAGAATTATCGGCGATACAGTGG, GTTGAGGTCGAGTTGCAGACG, CAAATTGACTGGTAAGATTTTCTTATTAGTGG, CTTCAATCCCAAAAACTCATATACAAATTCATC). PCR reactions were carried out with KAPA2G Robust polymerase (Sigma Aldrich) using either phage lysate or bacterial colonies as template. Amplified products were resolved on 1.5% agarose gels and stained with GelRed (Sigma-Aldrich).

## Supporting Information

Supplementary Tables 1-6 and Supplementary Figures 1-3.

## Author Contributions

Nan Hao, Conceptualization, Data curation, Formal analysis, Investigation, Writing – original draft, Writing – review and editing, Visualization

Sarah Vreugde, Conceptualization, Resources, Writing – review and editing

Robert Fitridge, Conceptualization, Resources, Writing – review and editing

Keith Shearwin, Conceptualization, Formal analysis, Writing – review and editing

## Notes

The authors declare no competing financial interest.

## ACKNOWLEDGMENTS

This research was supported by AusHealth. We gratefully acknowledge the staff of the Queen Elizabeth Hospital MDF Clinic for assistance with sample collection. We acknowledge the use of facilities, scientific and technical assistance (Christopher Leigh) of Adelaide Microscopy at Adelaide University, a Microscopy Australia (ROR: 042mm0k03) facility enabled by NCRIS.

